# Loss of Sigma-2 Receptor/TMEM97 Attenuates Cyclophosphamide-Induced Bladder Pain-Like Behavior in Female Mice

**DOI:** 10.64898/2026.12.12.773409

**Authors:** Bhavya A. Jaiswal, Veronica M. Hong, Mursal M. Hussein, Zubab H. Syed, Myra Z. Khan, Michael Ojo, Natalia Valderrama Pena, Benedict J. Kolber

**Affiliations:** Department of Neuroscience and Center for Advanced Pain Studies, School of Behavioral and Brain Sciences, University of Texas at Dallas, Richardson, TX; Division of Gastroenterology, Hepatology and Nutrition, Department of Medicine, School of Medicine, University of Pittsburgh, Pittsburgh, PA; Pittsburgh Center for Pain Research, University of Pittsburgh, Pittsburgh, PA, USA

**Author notes:** Corresponding Author: Benedict J. Kolber, Ph.D., University of Texas at Dallas, Richardson, TX, USA.

**Keywords:** Chronic pain, Visceral pain, Nociception, Interstitial cystitis/ Bladder Pain Syndrome, Cyclophosphamide, Bladder, Sigma-2 Receptor/TMEM97

## Abstract

Chronic pain remains poorly treated by current analgesics, and the Sigma-2 receptor/TMEM97 (σ2/TMEM97) has emerged as a promising non-opioid target. Although numerous putative ligands have established the analgesic potential of σ2/TMEM97 across different pain models, there is a limited basic biological understanding of the protein itself. The present study investigated the pain modulatory role of σ2/TMEM97 in a cyclophosphamide (CYP)-induced interstitial cystitis/bladder pain syndrome (IC/BPS) model at a histological, behavioral and physiological level. *In situ* hybridization (ISH) revealed high *Tmem97* expression in the urothelial layer of wildtype (WT) bladder and confirmed absence of *Tmem97* expression in global *Tmem97* knockout (*Tmem97* KO) bladder tissue. In CYP-treated mice, hematoxylin and eosin (H&E) staining revealed some thickening of the urothelium and muscularis in *Tmem97* KO bladders compared to WT, indicating that loss of *Tmem97* leads to injury-induced tissue changes. Voiding behavior was unchanged at baseline and after injury in both genotypes, and CYP treatment increased abdominal mechanical sensitivity following bladder injury in both genotypes. Surprisingly, urinary bladder distention-evoked visceromotor responses (UBD-VMR) were significantly reduced in *Tmem97* KO mice after CYP treatment at both 30 and 60 mmHg pressures. Thus, σ2/TMEM97 is required for the development of distension-evoked bladder hypersensitivity, and its loss affects injury-induced bladder pathology. Overall, these findings identify σ2/TMEM97 as a potential modulator of visceral nociception and a therapeutic target for IC/BPS.

## 1. INTRODUCTION

Chronic pain affects roughly 27% of the world’s population [1] and can substantially impair quality of life and daily functioning [2]. Among chronic pain conditions, interstitial cystitis/bladder pain syndrome (IC/BPS) is particularly debilitating with bladder-associated pain often accompanied by urinary urgency, incontinence, and increased urinary frequency that can disrupt sleep, work, and daily activities. Current pain management for IC/BPS encompasses various approaches including lifestyle interventions, pelvic-floor physical therapy, bladder-directed treatments, and systemic analgesic treatment. However, therapeutic responses are variable and unable to provide complete pain relief. The heterogeneous and incomplete understanding of IC/BPS pathophysiology further complicates the development of effective treatments, while current analgesic-related adverse effects may limit long-term use [3]. Discovering new therapeutic targets is necessary to develop novel approaches to improve IC/BPS pain management.

The Sigma-2 receptor/TMEM97 (σ2/TMEM97), encoded by the *Tmem97* gene, has emerged as a potential therapeutic target for chronic pain. σ2/TMEM97 is a transmembrane protein localized predominantly to the endoplasmic reticulum, with additional localization reported in lysosomal and plasma-membrane compartments [4]. Multiple structurally distinct σ2/TMEM97 ligands have demonstrated antinociceptive effects in preclinical pain models of neuropathic, inflammatory, and visceral pain [4–12]. Several σ2/TMEM97 ligands, including UKH-1114, DKR-1005, and DKR-1051, reduced spared nerve injury (SNI)-induced mechanical hypersensitivity in mice [7]. Subsequent studies similarly reported reversal of mechanical hypersensitivity via additional σ2/TMEM97-selective ligands in the SNI model [6]. Notably, the σ2/TMEM97 ligand, FEM-1689, selectively reversed SNI-induced mechanical hypersensitivity in wildtype (WT) mice but not in global *Tmem97* knockout (*Tmem97* KO) mice [7, 8], confirming its σ2/TMEM97-dependent antinociceptive effect in neuropathic pain. In a model of general visceral pain, CM-398, another putative σ2/TMEM97 ligand, dose-dependently reduced nocifensive behavior in acetic acid-evoked visceral pain-like responses in male mice [9].

Despite growing evidence that σ2/TMEM97 ligands attenuate pain-related behaviors across neuropathic, inflammatory, and visceral pain models [4–12], the role of σ2/TMEM97 in inflammatory bladder-specific visceral nociception remains limited. This study investigated whether genetic disruption of *Tmem97* alters bladder pain-like hypersensitivity and voiding behaviors in a repeated cyclophosphamide (CYP)-induced preclinical model of IC/BPS. We hypothesized that endogenous σ2/TMEM97 plays a protective pain-modulatory role during CYP-induced IC/BPS and that global *Tmem97* deletion would exacerbate CYP-induced hypersensitivity at both behavioral and physiological levels. To test this, we characterized CYP-associated behavior, physiology, bladder pathology structure, and examined whether CYP exposure altered the anatomical distribution of *Tmem97* mRNA within the bladder.

## 2. METHODS

### 2.1 Animal care and use

All mice were bred and maintained in the University of Texas at Dallas animal facility in accordance with National Institutes of Health (NIH) guidelines. All procedures were approved by the Institutional Animal Care and Use Committee (IACUC) at the University of Texas at Dallas (Dallas, Texas; protocol #2023-0092). Animals were housed under a 12/12-hour light and dark cycle (white lights on starting at 0600, red lights on starting at 1800) with *ad libitum* access to corncob bedding, rodent chow, and water.

C57BL/6J wildtype (WT) mice were obtained from Jackson Laboratories (stock #000664) and were bred in-house for less than 4 generations prior to replenishment with Jackson stocks. The global *Tmem97* knock-out (KO) mice (Mouse Resource & Research Centers, *Tmem97*^tm1(KOMP)Vlcg^, stock #050147-UCD) were generated and donated by Daniel Liebl (University of Miami, Florida) and backcrossed with wild-type C57BL6/J mice >10 generations [13]. All animals were genotyped using ear-clipped tissue digests as previously described [10]. WT animals were obtained from *Tmem97*^+/+^ x *Tmem97*^+/+^ matings and *Tmem97* KO mice were obtained from *Tmem97*^-/-^ x *Tmem97*^-/-^ matings.

Adult female mice aged 8-12 weeks were used for experiments to ensure consistency with previously established urinary bladder distension-evoked visceromotor response (UBD-VMR) methodology [14, 15]. Moreover, the transurethral catheterization approach is technically challenging in male mice [16] and has been optimized and routinely applied in female mice [17–19]. At the experimental endpoint, mice were euthanized followed by transcardial perfusion and bladder tissue collection.

### 2.2 Induction of Interstitial Cystitis/Bladder Pain Syndrome (IC/BPS)

To induce bladder pain-like sensitivity in mice, cyclophosphamide (100 mg/kg, Sigma-Aldrich, Cat. No. C0768-1G) was administered by intraperitoneal (i.p.) injection three times over 5 days. Saline control mice received weight-matched saline injections according to the same schedule. WT and global *Tmem97* KO female mice were assigned to one of two i.p. treatment groups: Saline or CYP (WT + saline, WT + CYP, *Tmem97* KO + saline, *Tmem97* KO + CYP). Mice were randomly assigned to each group by a third experimenter (MMH) who was not involved in behavioral, physiological, or histological testing and analysis. Each experimental group consisted of a series of cohorts that included 1-2 mice per cohort. Mice were assigned arbitrary numbering, independent of their experimental group, that was inputted into a random number generator (random.org) to form all cohorts. Randomization of animal/cohort assignment was done while ensuring 9-13 mice per experimental group. All experimenters conducting experiments and analyzing outcomes were blinded to animal ID, genotype, and treatment.

### 2.3 Pain-like Behaviors

For all behavioral experiments, the *a priori* goal was to have 8-10 mice per group. Mice were tested over several cohorts due to the low-throughput of the UBD-VMR assay, which precludes large n, single cohort studies. Sample sizing was determined by strain availability and feasibility of experiment logistics. During testing, some baseline trials for the abdominal von frey and the void spot assays were not collected so those mice were excluded from post-treatment analysis. For the UBD-VMR data collection, animals were excluded if they lacked clear electromyogram results during “pre-distention” trials or if other unplanned events occurred. Behavioral testing was performed 5-8 days after the first CYP injection. Cohorts of mice were tested ∼four mice per day (2 cohorts) for abdominal von Frey (06:00 to 10:00) and real-time void spot assays (10:00 to 14:00). For these assays, one cohort had baseline (pre-treatment) recordings collected while the other cohort simultaneously had experimental (post-treatment) recordings collected. This was followed by two days of consecutive UBD-VMR experiments (09:00 to 15:00; 2 mice per day) (**Fig. 1**).

**Figure 1.**
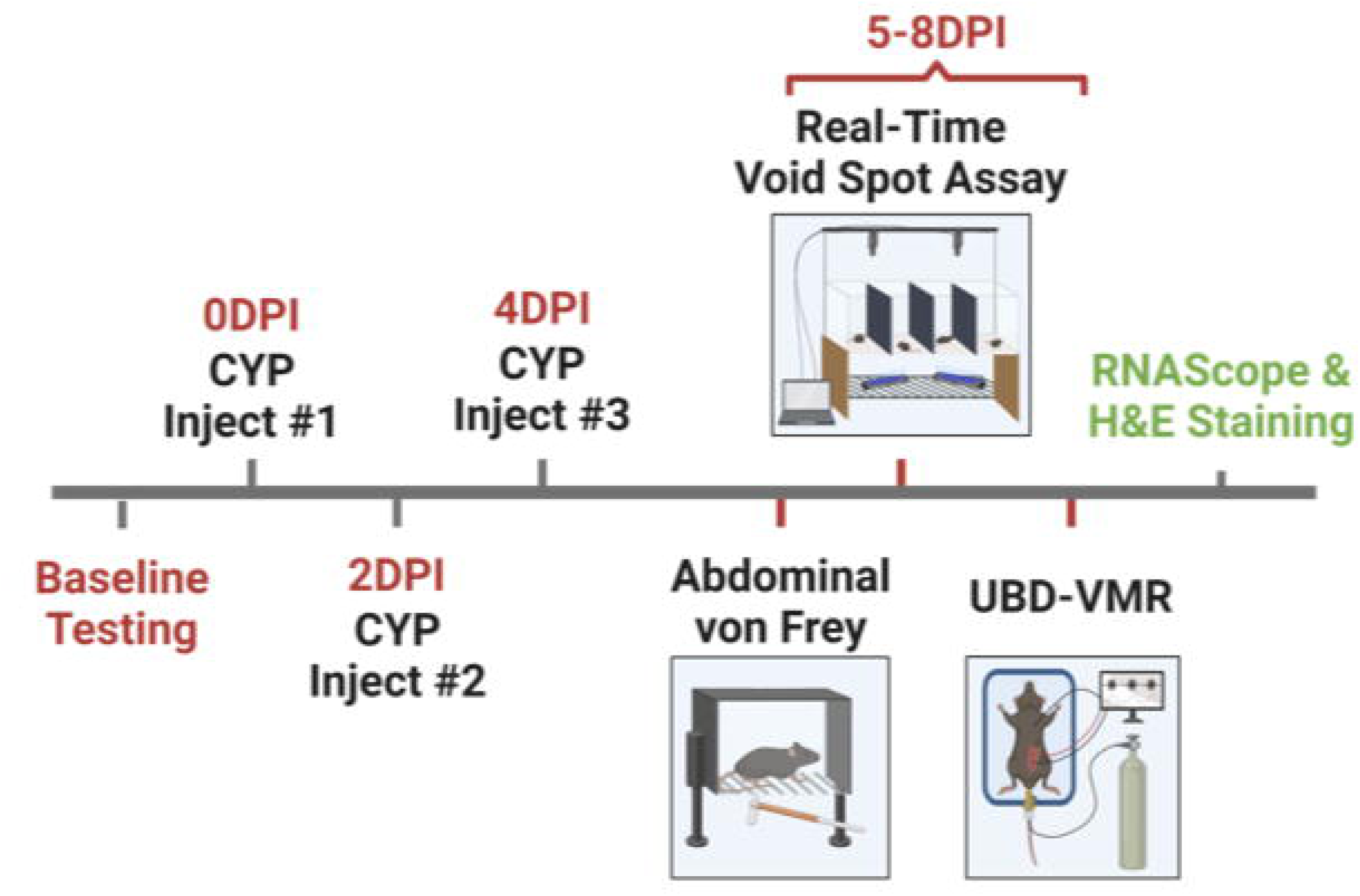
Experimental timeline and overview. Mice were injected with 100mg/kg cyclophosphamide (CYP) over the course of four days at 0, 2, and 4 days post injection (DPI). Between 5-8 DPI, experimental (post) data were collected for all three behavioral assays. Following the last behavioral assay, mice’s bladders were perfused, extracted, and stored at -80° C until cryosection. Subsequent analyses include RNAscope^®^ and H&E staining histology.

#### 2.3.1 Abdominal von Frey

Evoked abdominal mechanical sensitivity was measured using calibrated von Frey filaments (Touch-Test Sensory Evaluator set, North Coast Medical Inc., Cat. No. NC12775-99) at baseline and 6 days after the first CYP injection. Behavioral testing was conducted in a dimly lit, temperature-controlled room maintained at (20-23°C) with continuous white noise (60 dB). Mice were acclimated in a transparent Plexiglass box (11.43cm^2^ x 16.51cm high with perforated lid) placed on a wired platform for at least 1.5 hours and then with the experimenter in the room for an additional 30 minutes. Calibrated von Frey filaments of different forces (2.56g, 1.28g, 0.64g, 0.32g, 0.16g, 0.08g, 0.04g, 0.02g) were applied to the lower abdomen region underneath the mouse. Mechanical stimulus-evoked withdrawal response, as characterized by sudden hunching, jumping and licking, was measured using the up-down method [20, 21]. Both the left and right abdominal regions were tested separately, with a 7.5-min interval between trials, and the values from both sides were averaged to calculate the 50% withdrawal threshold.

#### 2.3.2 Real-Time Void Spot Assay (RT-VSA)

Micturition in awake, freely moving mice was assessed over 3 hours per mouse using a modified RT-VSA with video monitoring under ultraviolet (UV) illumination adapted from Dalghi et al [22, 23]. Two individual acrylic recording chambers (23cm x 15cm x 17cm) were placed on filter paper (Cytiva Whatman™ 3MM Chr, Cat. No. 3030-700) over a transparent platform illuminated from below with UV lights. Overhead cameras captured top-down images at one frame per second.

After recording, videos were manually analyzed across the 3 hour period. After each void, a screen shot was taken of the entire chamber for post-processing. The number of voids was counted for each screenshot. For void volume, each screenshot was analyzed using ImageJ/Fiji software (open-source program, MacOS x86-64)[24]. The urine spot was circled and the surface area was quantified after calibration from pixels to cm^2^ using the “set scale” option provided by the software. Total urine-spot area was calculated as the sum of individual spot areas for each mouse for the entire 3 hour trial. Spot area was converted to an estimated void volume using a linear standard curve with a y-intercept of 0 generated from pipetting a series of known mouse urine volumes (1, 2, 3, 4, 5, 7, 10, 15, 20, 25, 30, 35, 40, 45, 50ul) on filter paper and measuring the surface area using ImageJ/Fiji. In this study, 1µl corresponds to 0.00132cm^2^. Voiding frequency and total voided volume were calculated, with microvoids being classified using a predefined threshold of <5 µL or <0.00650 cm². Additionally, ANY-maze video tracking software (Stoelting Co., Version: 7.67) was used to analyze animal locomotion during the entire 3 hour trial, allowing calculation of total distance (m) travelled and total mobile time (s) during the RT-VSA.

### 2.4 Urinary Bladder Distention-Evoked Visceromotor Response (UBD-VMR)

UBD-VMR was measured as reflexive electromyographic (EMG) activity of the external oblique muscle in response to controlled bladder distension. All UBD-VMR experiments were performed 7-8 days after the first injection of CYP [14, 25]. Mice were initially anesthetized with 2.0-2.5% isoflurane and ∼500-800 cc/min O^2^. The EMG recording silver wire electrodes were implanted into the left external oblique abdominal muscle, and a ground electrode was placed subcutaneously in the chest region through a small incision. A lubricated transurethral catheter (BD Insyte™ IV Catheter, 1.422cm x 24GA, Cat. No. 381511) was inserted into the bladder through the animal’s urethra.

Isoflurane was then lowered to 1.5% and reduced stepwise by 0.125% every 10 minutes until a maintenance of 0.8-1.0% was reached. Body temperature was maintained at 37.5±0.5 °C [14] throughout the surgery, isoflurane step-down and recording. Following a 10 minute stabilization period at the final anesthetic concentration, compressed air was delivered through the transurethral catheter to distend the bladder. “Pre-distention” trials using a visceral pain stimulator [25] were used to verify correct isoflurane anesthesia depth. Following stable trials, experimental trials commenced with alternating trials of 30 and 60 mmHg pressure. Each distention lasted for 20s over 10 trials per pressure with 1-2 minute intertrial intervals. EMG signals were amplified and digitized using a CED 1401 interface (Cambridge Electronic Design, Serial No. M6142) and acquired using Spike2 software (Cambridge Electronic Design, Version: 10.07). Raw EMG data were analyzed using a custom MATLAB script (MathWorks, Version: 9.9.0, R2020b) to quantify UBD-VMR responses [25].

### 2.5 Bladder Pathophysiology and Histology

Following the UBD-VMR assay, mice were euthanized, and cardiac perfusion was used to fix bladders which were collected for histological and molecular analyses. Hematoxylin and Eosin (H&E) staining was used to assess CYP-associated bladder pathology, and RNAscope^®^ *in situ* hybridization (ISH) was performed to visualize and quantify *Tmem97* mRNA within the bladder wall.

#### 2.5.1 Sample Extraction and Preparation

Mice were transcardially perfused with ice-cold 1X phosphate-buffered saline (PBS, 7.4 pH), followed by 4% paraformaldehyde (PFA, 7.4 pH). The mice were then dissected, bladder tissue extracted, and post-fixed in 4% PFA, and cryoprotected sequentially in 10%, 20% and 30% sucrose solutions for 24 hours each. Bladders were bisected longitudinally and embedded in optimal cutting temperature (OCT, Fisher Scientific, Cat. No. 4585) compound with the luminal surface oriented upward. Samples were frozen in an ethanol/dry-ice bath and sectioned on a cryostat at -20°C. Sections were collected at the thickness of 20µm for H&E and RNAscope^®^, with four crescent-shaped bladder sections mounted directly onto each Superfrost™ Plus slide (Fisher Scientific, Cat. No. 1255015) and stored at −80°C until further use. Slides were selected for H&E and RNAscope^®^ such that they would be adjacent in numerical order, for ease of comparison between the staining techniques.

#### 2.5.2 RNAscope^®^ *in situ* hybridization (ISH)

RNAscope^®^ ISH was performed on 20-µm bladder cryosections as previously described [10] using the RNAscope^®^ Multiplex Fluorescent Reagent Kit v2 (Advanced Cell Diagnostics, Cat. No. 323100). Bladder sections were post-fixed in 10% neutral buffered formalin (NBF) at 4°C for 15 minutes, and dehydrated sequentially in 50%, 75%, 100% and another 100% ethanol for 5 minutes each. Endogenous peroxidase activity was quenched with 1:2 diluted H_2_O_2_ for 10 minutes at room temperature, followed by washes in distilled water. For target retrieval, slides were immersed in distilled water preheated to 95-97°C briefly, followed by 1X Target Retrieval reagent, prepared from 10X Target Retrieval reagent (Advanced Cell Diagnostics, Cat. No. 322000), at 95-97°C for 5 minutes. Slides were then rinsed in distilled water briefly and 100% ethanol for 3 minutes. After slides were fully air-dried, a hydrophobic barrier was drawn around the tissue using an ImmEdge® Hydrophobic Barrier Pen (Vector Laboratories, Cat. No. H-4000). Sections were then treated with Protease III (Advanced Cell Diagnostics, Cat. No. 322337) and incubated at 40°C for 25min before hybridization with the *Tmem97* target probe (Advanced Cell Diagnostics, Cat. No. 527591) for 2 hours at 40°C. Signal amplification was performed sequentially with AMP1, AMP2, and AMP3 reagents for 30, 30, and 15 minutes respectively at 40°C with 2 minute washes in 1X Wash Buffer, prepared from 50X Wash Buffer (Advanced Cell Diagnostics, Cat. No. 310091), in between steps. Sections were incubated with HRP-C1 solution for 15 minutes at 40°C, followed by signal development using 50ug Opal 570 fluorophore (Fisher Scientific, Cat. No. NC1601878) for 30 minutes at 40°C. Slides were washed and cover-slipped using DAPI-containing hardset antifade mounting media (Vector Laboratories, Cat. No. H-1500-10), then stored at 4°C.

#### 2.5.3 Hematoxylin and Eosin (H&E) Staining

H&E staining was used to assess overall bladder-wall architecture and identify changes in urothelial, submucosal, and muscular layers. Sections, mounted on slides, were adjacent to sections stained above with ISH. Bladder sections (20µm) were stained with filtered 0.1% Hematoxylin solution (Sigma-Aldrich, Cat. No. MH516) for 4 minutes and rinsed under gently running tap water for 5 minutes. Sections were differentiated in acid alcohol (10% acetic acid in 95% ethanol) for 1 minute and rinsed under running tap water for 1 minute. Sections were counterstained with 0.5% eosin (G-Biosciences, Cat. No. 786-1060), rinsed in distilled water until excess eosin was removed, and dehydrated sequentially in 50% and 70% ethanol for 3 minutes each, 95% ethanol for 30 seconds, and 100% ethanol for 1 minute. Sections were cleared in xylene for 4 minutes, cover-slipped using Cytoseal mounting medium (Epredia, Cat. No. 8310-16) and allowed to dry overnight.

#### 2.5.4 Bladder Imaging and Quantification

For ISH imaging, bladder sections were imaged using a confocal microscope (Olympus Evident 1X73, Serial No. 3H48772) at 4X magnification with a TRITC-compatible filter set to detect *Tmem97* signal, pseudo-colored as magenta. Regions of interest (ROIs) were subsequently acquired at 20X magnification, and the corresponding location of the 20X image is indicated by a red box in the 4X representative image. ImageJ/Fiji software (open-source program, MacOS x86-64) [24] was used for ISH quantification. ISH bladder images were first converted to 8-bit grayscale images. Measurement parameters were set to record area, area fraction, and threshold, which defined positive *Tmem97* signal (positive pixel area) as pixel brightness falling within a specified range of values. Using this same specific range of values, these image acquisition and measurement parameters were kept constant across all sections and experimental groups. ROIs for total bladder area, urothelium, submucosa, and muscularis were manually delineated using corresponding H&E-stained sections as a morphological reference. *Tmem97* signal was measured as the positive pixel area within an ROI, which was divided by total ROI pixel area to generate relative percentages of *Tmem97* expression. Additionally, the percentage of *Tmem97* positive pixel area within each layer was normalized to percentage of *Tmem97* positive pixel area across the total bladder section.

For H&E imaging, bladder section regions were imaged at 20X magnification using a slide scanner (Olympus Evident Scientific VS200) and then parsed together to create high-resolution 4X images. Images were calibrated using a stage micrometer slide, and quantitative measurements were performed in ImageJ/Fiji software (open-source program, MacOS x86-64)[24]. For the urothelium and muscularis layers, four spatially separated, non-overlapping ROIs were randomly selected, their layer thickness measured in µm, and all four measurements averaged for each bladder section. Specifically, ROIs were manually delineated as a line spanning from each layer’s inner to outer surface. For the submucosa, an ROI was selected by tracing the entire length of the submucosal space. This submucosal area was then divided by the total bladder-wall area, and the submucosa-to-total bladder-wall area ratio was calculated as a percentage for each bladder section.

### 2.6 Statistics and Experimental Rigor

All experiments were performed and analyzed blinded to both genotypes (WT vs *Tmem97* KO) and treatment (CYP vs saline). GraphPad Prism (Version: 10) was used for all statistical analysis. Two-way ANOVA was used to compare the thickness of the different layers of the bladder across genotype and treatment. Welch’s t test was used to compare total bladder *Tmem97* expression between treatments. Two-way ANOVA was used to compare regional *Tmem97* expression as well as regional *Tmem97* expression normalized to total *Tmem97* expression, across treatment. Three-way ANOVA was used to compare differences in voidance volume and frequency and mobility across time, genotype, and treatment. Three-way ANOVA with Sidak’s multiple comparison post-hoc tests was used for abdominal von Frey analysis across time, genotype, and treatment. Repeated measures (RM) two-way ANOVA was used for UBD-VMR assay with post-hoc uncorrected Fisher’s LSD tests. P values <0.05 were considered statistically significant (*).

## 3. RESULTS

### 3.1 *Tmem97* mRNA is highly concentrated in the urothelium of WT mice

To validate the loss of *Tmem97* expression within the bladder of global *Tmem97* KO mice and to characterize its distribution within the bladder wall, we performed *in situ* hybridization (ISH) RNAscope^®^ for *Tmem97* mRNA on bladder tissue of WT and global *Tmem97* KO mice following saline or CYP treatment (**Fig. 2**). In WT mice, *Tmem97* mRNA was detected across all three bladder layers -urothelium, muscularis, and submucosa -but was highly concentrated within the urothelium (**Fig. 2A, B**). Consistent with previous literature [10], no *Tmem97* mRNA was observed in the bladder tissue of *Tmem97* KO mice in both saline and CYP conditions, confirming knockout validation at the tissue level (**Fig. 2C, D**).

**Figure 2.**
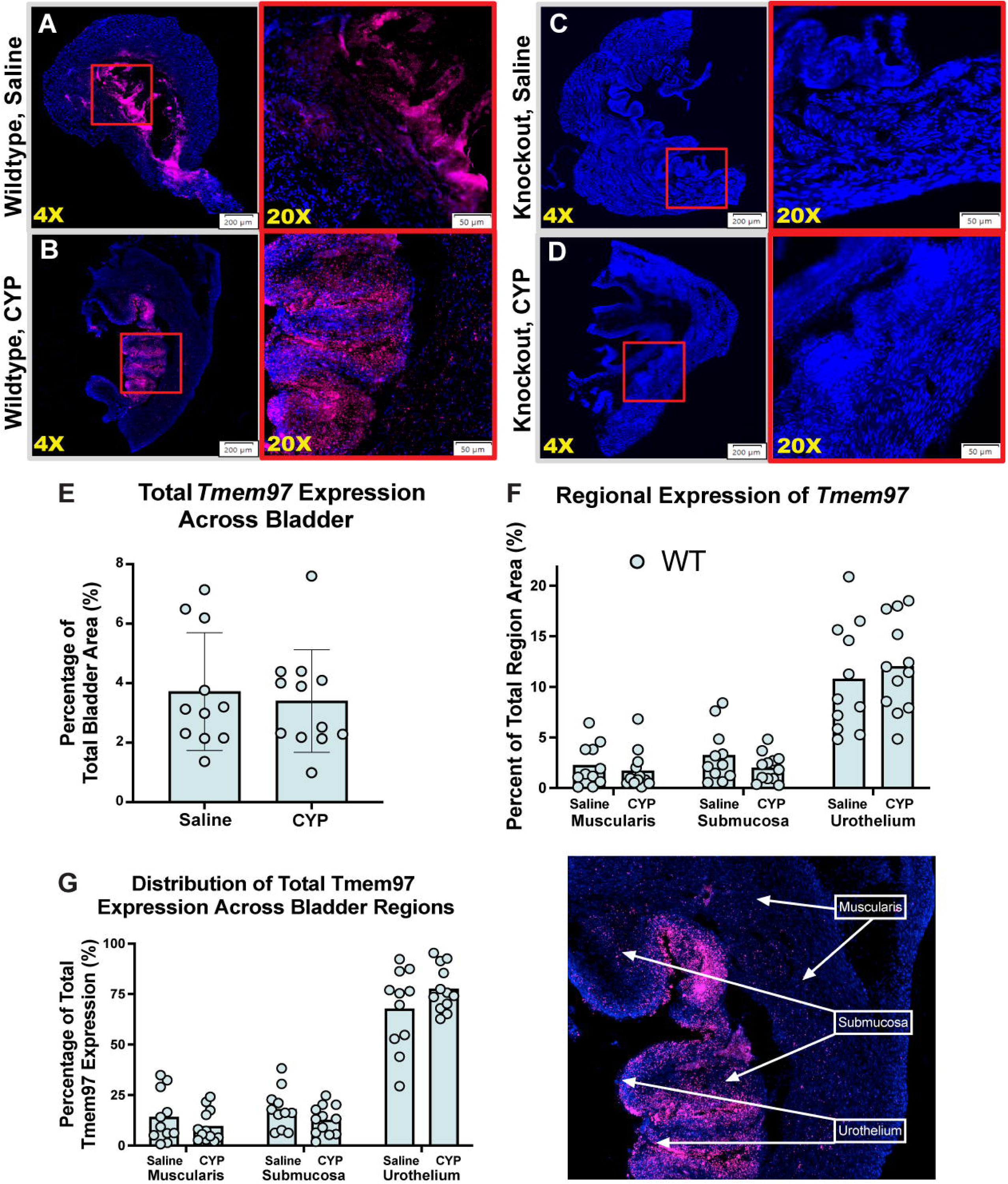
Representative images and quantification of *in situ* hybridization for *Tmem97* expression in WT and *Tmem97* KO mice post treatment with either saline or CYP. (A-D) ISH images depict *Tmem97* mRNA expression (magenta) in bladder tissue of wildtype and *Tmem97* KO mice, counterstained with DAPI (blue). Images taken at 4X and 20X via confocal microscope. (E-G) Cumulative *Tmem97* expression in bladder, cumulative *Tmem97* expression in each bladder region/layer, and percent of total *Tmem97* expression that is in each region/layer were calculated. Two-way ANOVA (F, G). Representative image bottom right shows labeling of bladder areas. Values are mean ± SEM. Each dot is a single bladder section, with 11-12 sections total from 2 mice quantified per wildtype experimental group to evaluate *Tmem97* expression in the bladder.

Fluorescence representing *Tmem97* mRNA expression in WT bladder tissue was measured as positive pixel area and quantified on both a total and regional area level. Total *Tmem97* expression across bladder was represented as the percentage of total bladder area that included positive fluorescence. Mean total percent expression was found to be higher for WT saline (3.717) compared to WT CYP group (3.403) (**Fig. 2E**). However, a two-tailed unpaired Welch’s t-test revealed no significant difference between saline and CYP groups in total percent area expression, indicating that CYP treatment did not alter overall *Tmem97* expression within the bladder under the conditions tested (t=0.4045, df=19.98, *p=*0.6902; **Fig. 2E**).

Next, *Tmem97* expression was analyzed within each bladder wall layer: the muscularis, submucosa, and urothelium. *Tmem97* expression (indicated as positive pixel area) was quantified based on what percent of bladder region area it occupied. A two-way ANOVA with Tukey’s multiple comparisons test revealed 63.80% of total variation was attributed to region (F*_(2,42)_*=70.2; \*\*\*\**p*<0.0001), 0.0283% to treatment (F*_(1,21)_*=0.0386; *p=*0.8462), and 0.936% to region x treatment (F*_(2,42)_*=1.03; *p*=0.3656) (**Fig. 2F**). Overall, *Tmem97* expression composed a greater percentage of the urothelium’s total area compared to the total area of muscularis or submucosa with no observable differences between the saline vs CYP treatment.

Finally, we wanted to observe the percent of total *Tmem97* expression in each bladder layer normalized to the entire bladder surface area. A two-way ANOVA with Tukey’s multiple comparisons test revealed 83.40% of total variation in expression distribution was attributed to region (F*_(2, 42)_*=123; \*\*\*\**p*<0.0001), 8.27x10^-9^% to treatment (F*_(1,21)_*=0.913; *p*=0.3502), and 1.31% to region x treatment (F*_(2,42)_*=1.93; *p*=0.1576) (**Fig. 2G**). There were no differences across treatment groups for any bladder region, in terms of *Tmem97* regional expression. This analysis revealed that within each treatment group, urothelium composed a significantly greater percentage of total *Tmem97* percent expression, compared to muscularis and submucosa, which had relatively similar percentage parts (**Fig. 2G**). Across all three analyses, *Tmem97* mRNA expression remained significantly concentrated in the urothelial layer of the bladder wall regardless of treatment condition.

### 3.2 Global *Tmem97* deletion is associated with a constitutive increase in bladder-wall layer thickness independent of CYP-induced submucosal edema

To determine whether *Tmem97* modulates CYP-induced bladder pathology, we quantified urothelial, muscularis, and submucosal thickness using H&E staining. The measurements were quantified both as raw thickness and as a proportion of total bladder-wall cross-section area, in WT and *Tmem97* KO mice following saline or CYP treatment (**Fig. 3A-D, E-G**). **Figure 3A-D** shows representative H&E images of each group: WT saline, WT CYP, *Tmem97* KO saline and *Tmem97* KO CYP.

**Figure 3.**
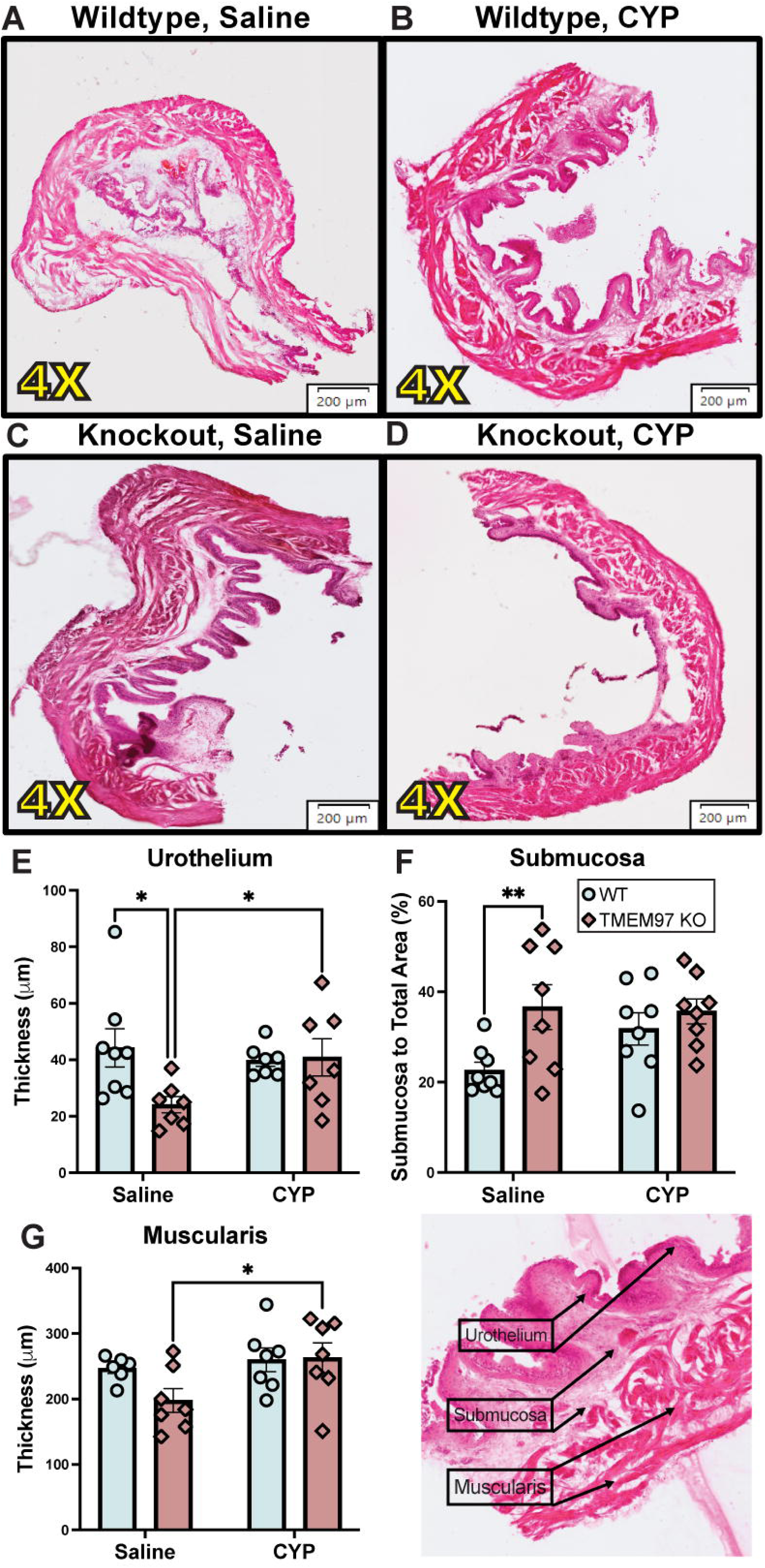
Representative images and quantification of H&E Staining of WT & *Tmem97* KO bladder tissue. (**A-D**) Representative Hematoxylin & Eosin (H&E) staining of bladders. Images taken at 20X via confocal microscope. 4X images constructed via parsing of 20X images using microscope slide scanner. Quantification of **(E)** Urothelium, **(F)** Submucosa Ratio, and **(G)** Muscularis to analyze the effects of CYP from 8 DPI on bladder layer structure. Representative image bottom right shows labeling of bladder areas. Two-way ANOVA, *\*p*<0.05 or *\*\*p*<0.01 with uncorrected Fisher’s LSD post-hoc analysis significance as indicated. Values are mean ± SEM. Each dot is a single bladder section, with 7-8 sections total from 2 mice quantified per experimental group.

For raw thickness using two-way ANOVA, we observed no significant effect of genotype (F*_(1,25)_*=3.35; *p*=0.0791), treatment (F*_(1, 25)_*=1.39; *p*=0.2498), or genotype x treatment (F*_(1,25)_*=4.14; *p*=0.0526) interaction for the urothelium layer (**Fig. 3E**). Post hoc comparisons with uncorrected Fisher’s LSD showed that *Tmem97* KO mice treated with saline had significantly thinner urothelium than WT saline mice (*p*=0.0102). Furthermore, within the KO group, mice treated with CYP had a significantly thicker urothelium compared to saline-treated controls (*p*=0.0345; **Fig. 3E**). No significant differences in urothelial thickness were observed between WT saline and WT CYP mice (individual *p*=0.5438) (**Fig. 3E**).

Measurements of the submucosal area to total area of the bladder revealed a significant genotype effect (F*_(1,28)_*=6.648; *p*=0.0155; **Fig. 3F**), with no significant treatment (F*_(1,28)_*=1.41; *p*=0.2449) or genotype x treatment (F*_(1,28)_*=2.16; *p*=0.1526) effects. Further post hoc analysis using uncorrected Fisher’s LSD revealed KO saline mice had a higher ratio of submucosal space compared to WT saline (individual *p*=0.0079; **Fig. 3F**). However, there were no significant differences observed in submucosal to total bladder area ratio between WT CYP and KO CYP, WT saline and WT CYP, and/or KO saline and KO CYP (**Fig. 3F**).

Analysis of muscularis thickness across groups revealed a significant treatment effect (F*_(1,23)_*=4.55; *p*=0.0438; **Fig. 3G**), with no significant genotype (F*_(1,23)_*=1.58; *p=*0.2213) or genotype x treatment (F*_(1,23)_*=2.02; *p*=0.1689) effects. Post hoc comparisons with uncorrected Fisher’s LSD showed that within the *Tmem97* KO group, mice treated with CYP had a significantly thicker muscularis compared to those treated with saline (individual *p*=0.0173; **Fig. 3G**). No significant differences in muscularis thickness were observed between WT saline and WT CYP mice (individual *p=*0.6260), indicating that WT mice did not show a further CYP-induced increase in muscularis thickness (**Fig. 3G**).

Together, data from both ISH and H&E staining establish that *Tmem97* expression is preferentially localized to urothelium in WT tissue and that *Tmem97* mRNA expression is absent in KO tissue. Furthermore, compared to WT tissue, KO bladder tissue exhibited significantly thinner baseline urothelium layers along with a larger percentage of submucosal area. Following CYP treatment, KO bladders experience a significant thickening of the urothelium and muscularis layers.

### 3.3 CYP treatment and/or global *Tmem97* deletion do not substantially alter voiding behavior in the real-time void spot assay

To assess whether *Tmem97* modulates CYP-induced behavioral changes, we evaluated a series of measures in WT and *Tmem97* KO mice. First, to determine whether *Tmem97* modulates CYP-induced changes in micturition behavior, we measured total voided volume and number of void spots before and after saline or repeated CYP treatment in WT and *Tmem97* KO mice using a modified real-time void spot assay (RT-VSA; **Fig. 4A, B**). For total voided volume, no significant main effects of time (*F*_(1, 41)_=0.0834, *p*=0.7743), genotype (*F*_(1, 41)_=0.324, *p*= 0.5724), or treatment (*F*_(1, 41)_=0.680, *p*=0.4143) were observed (**Fig. 4A**). Additionally, no significant interaction effects between time x genotype (*F*_(1, 41)_= 0.432, *p*=0.5148), time x treatment (*F*_(1, 41)_=1.478, *p*=0.2311), treatment x genotype (*F*_(1, 41)_=0.003, *p*=0.9550), or time x treatment x genotype (*F*_(1, 41)_= 0.549, *p=* 0.4630), were observed (**Fig. 4A**). Similarly, for the number of void spots no significant main effects of time (*F*_(1, 41)_=1.759, *p*=0.1920), genotype (*F*_(1, 41)_=0.017, *p*=0.8964), or treatment (*F*_(1, 41)_=0.126, *p*=0.7240) were observed (**Fig. 4B**). Additionally, no significant interaction effects between time x genotype (*F*_(1, 41)_=0.661, *p*=0.4209), time x treatment (*F*_(1, 41)_=2.506, *p=*0.1211), treatment x genotype (*F*_(1, 41)_=0.126, *p*=0.7240), or time x treatment x genotype (*F*_(1, 41)_=0.002, *p*=0.9661), were observed (**Fig. 4B**).

**Figure 4.**
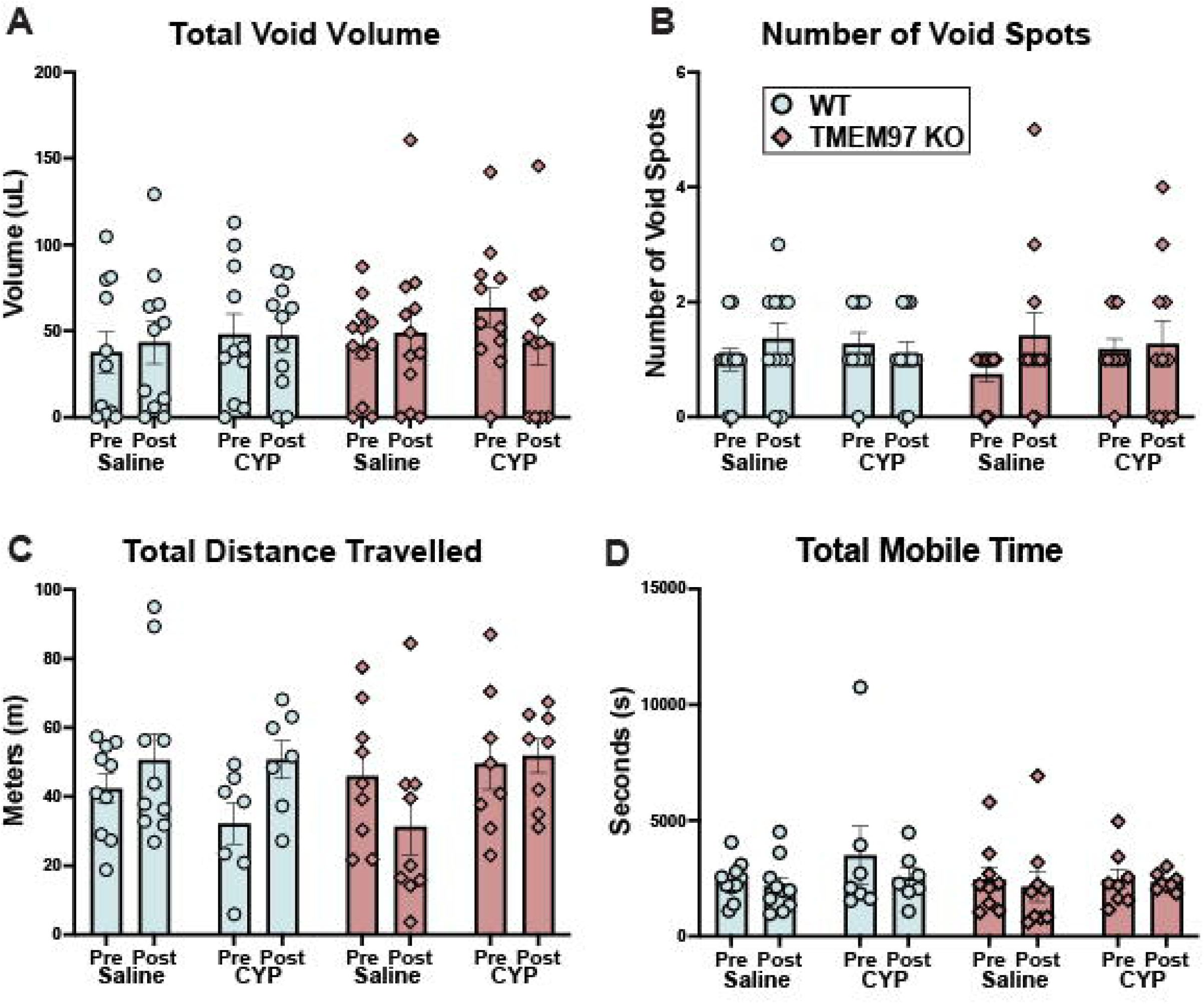
Real Time-Void Spot Assay (RT-VSA) results for wildtype (WT) and *Tmem97* knockout (KO) mice 5-6 days post treatment with either saline or CYP. (**A-D**) No effects of time (pre (baseline) vs post), genotype (WT vs KO) or treatment (Saline vs CYP) were observed in (A-B) voiding responses nor in (C-D) locomotion during the experiment. Three-way ANOVA. Values are mean ± SEM. n = 8-12 per group.

To further characterize behavioral responses during the three-hour observation period, total locomotor activity was assessed. Measures included total distance traveled and total mobile time (**Fig. 4C, D**). For total distance travelled, there was no significant main effect of time (*F*_(1, 30)_=0.9918, *p=*0.3273), genotype (*F*_(1, 30)_=0.01356, *p=*0.9081), or treatment (*F*_(1, 30)_=0.4077, *p=*0.5280) (**Fig. 4C**). Further analysis did however reveal a significant Pre/Post × Genotype interaction (F*_(1, 30)_*=7.185, *p*=0.0118), indicating that changes in locomotor activity between baseline and experimental testing differed between WT and *Tmem97* KO mice independent of treatment (**Fig. 4C**). No significant interaction effect of time and treatment (*F*_(1, 30)_=3.458, *p=*0.0728), genotype and treatment (*F*_(1, 30)_=2.398, *p=*0.1320), or time, genotype, and treatment (*F*_(1, 30)_=0.1919, *p=*0.6645) was observed for total distance travelled (**Fig. 4C**). For total mobile time, no significant main effect of time (*F*_(1, 30)_=1.268, *p*=0.2691), genotype (*F*_(1, 30)_=0.5156, *p=*0.4783), or treatment (*F*_(1, 30)_=0.9973, *p=*0.3259) was observed (**Fig. 4D**). Furthermore, no significant interaction effect of time x genotype (*F*_(1, 30)_=0.2627, *p=*0.6120), time x treatment (*F*_(1, 30)_=0.1474, *p=*0.7037), treatment x genotype (*F*_(1, 30)_=0.6060, *p=*0.4424), or time x treatment x genotype (*F*_(1, 30)_=0.4036, *p=*0.5301) was observed for total mobile time (**Fig. 4D**).

### 3.4 Abdominal mechanical hypersensitivity increased following CYP-induced bladder injury

Next, we evaluated abdominal mechanical hypersensitivity at baseline and following treatment (saline or CYP) by measuring mechanical 50% withdrawal thresholds using the abdominal up/down von Frey assay in WT and *Tmem97* KO mice (**Fig. 5**). We found a statistically significant effect of time (*F*_(1, 39)_=38.38, *p*<0.0001) but no significant effects of genotype (*F*_(1, 39)_=1.746, *p*=0.19) or treatment (*F*_(1, 39)_=0.34, *p*=0.56) were observed (**Fig. 5**). Additionally, no significant interaction effects between time x genotype (*F*_(1, 39)_= 0.78, *p*=0.38), time x treatment (*F*_(1, 39)_=4.0, *p*=0.051), treatment x genotype (*F*_(1, 39)_=3.2, *p*=0.081), or time x treatment x genotype (*F*_(1, 39)_= 1.8, *p*=0.19), were observed (**Fig. 5**). Post-hoc comparisons within each treatment/genotype pair (i.e. with the main effect of time) showed significant decreases in the 50% withdrawal threshold for both the WT-CYP mice (*p*=0.008) and KO-CYP mice (*p*=0.02) suggesting a small effect of CYP treatment. Surprisingly, all four groups showed some level of hypersensitivity at the post-treatment time point suggesting some unexpected potential for a re-test effect in these experiments.

**Figure 5.**
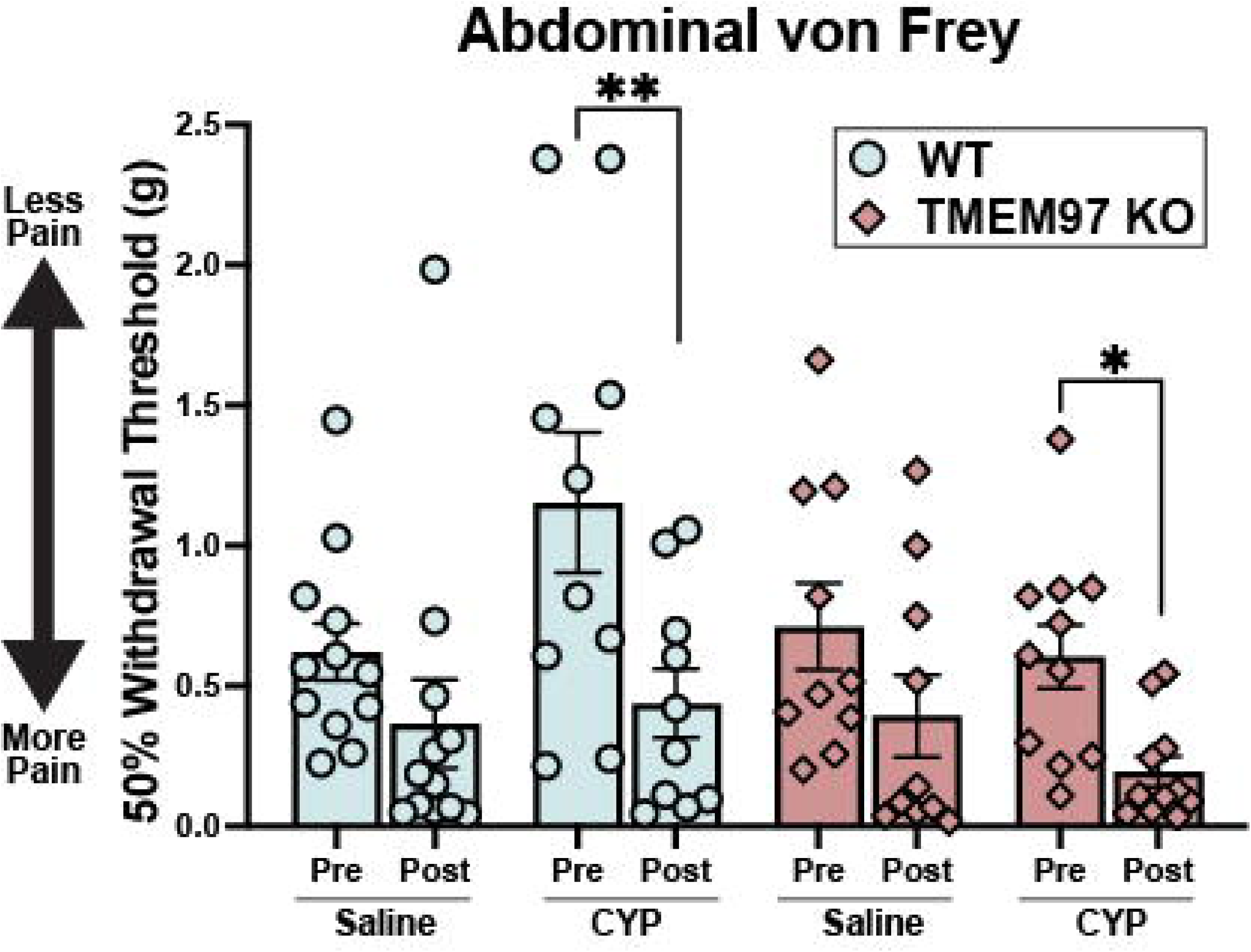
Abdominal von Frey results for wildtype (WT) and *Tmem97* knockout (KO) mice 5-6 days post treatment with either saline or CYP. CYP decreases the 50% withdrawal threshold in both WT and KO mice compared to baseline (pre). Three-way ANOVA followed by Sidak’s post-hoc analysis (*\*p*<0.05, *\*\*p*<0.01). Values are mean ± SEM. n = 10-12 per group.

### 3.5 Global *Tmem97* deletion reduces CYP-induced bladder distention-evoked visceromotor responses

To assess whether *Tmem97* modulates CYP-induced visceral nociception at the physiological level, we measured urinary bladder distention-evoked visceromotor responses (UBD-VMR) at 30 and 60 mmHg of pressure in WT and *Tmem97* KO mice following saline or CYP treatment (**Fig. 6A, B**).

**Figure 6.**
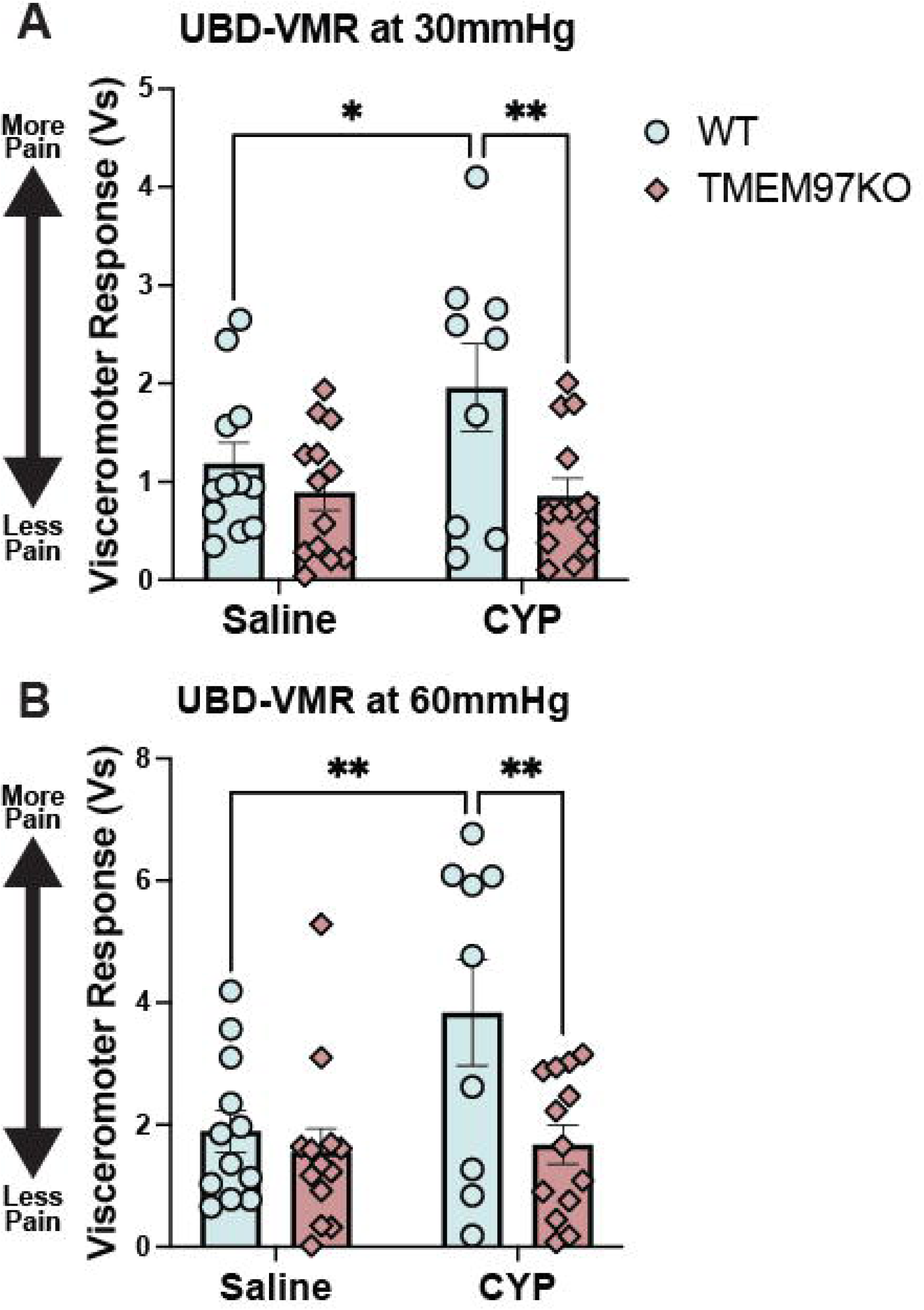
UBD-VMR results for WT and *Tmem97* KO mice after bladder injury. **(A)** WT mice but not KO mice show higher UBD-VMR after CYP treatment during moderately nociceptive 30 mmHg bladder distentions. **(B)** WT mice but not KO mice show higher UBD-VMR after CYP treatment during higher nociceptive 60 mmHg bladder distentions. Repeated measures (RM) two-way ANOVA, followed by uncorrected Fisher’s LSD post-hoc analysis (*\*p*<0.05, *\*\*p*<0.01). Values are mean ± SEM. n = 9-13 per group.

Looking specifically at the relatively innocuous 30 mmHg distention pressure, two-way ANOVA showed a significant genotype effect (F*_(1,43)_*=7.869; *p*=0.0075) with no significant treatment (F*_(1,43)_*=2.21; *p*=0.1441), or treatment x genotype interaction effect (F*_(1,43)_*=2.68; *p* =0.1087) (**Fig. 6A**). Post hoc analysis with uncorrected Fisher’s LSD revealed CYP treatment significantly increased the VMR in WT mice relative to WT saline controls (*p*=0.0424; **Fig. 6A**). Comparing the CYP treatment between genotypes, *Tmem97* KO mice show a significant reduction in the VMR compared to the WT CYP mice (*p*=0.0042; **Fig. 6A**). There is no significance between WT saline and KO saline (*p*=0.3945), or KO saline and KO CYP (*p*=0.9105) (**Fig. 6A**).

At the 60mmHg distension pressure, two-way ANOVA showed both a significant treatment (F*_(1,43)_*=4.834; *p*=0.0333) and genotype (F*_(1,43)_*=7.116; *p*=0.0107) effect, with no significant treatment x genotype interaction effect (F*_(1,43)_*=3.797; *p*=0.0579) (**Fig. 6B**). Post hoc analysis with uncorrected Fisher’s LSD revealed CYP treatment significantly increased the VMR in WT mice relative to WT saline controls (*p*=0.0081; **Fig. 6B**). This CYP-induced increase was significantly attenuated in *Tmem97* KO mice. Comparing the CYP treatment between genotypes, *Tmem97* KO mice show a significant reduction in the VMR compared to the WT CYP mice (*p*=0.0030; **Fig. 6B**). Furthermore, there is no significance between WT saline and KO saline (*p*=0.5989), or KO saline and KO CYP (*p*=0.8517) (**Fig. 6B**).

Together, these data indicate that CYP treatment increases bladder distention-evoked visceromotor responses in WT mice, and that this CYP-induced increase is absent in *Tmem97* KO mice. These data from WT mice are consistent with CYP-induced bladder hypersensitivity [14, 15] but the KO mice data are contrary to our hypothesis that disruption of *Tmem97* would lead to an increase in bladder pain responses.

## 4. DISCUSSION

In this study, global *Tmem97* deletion was associated with a reduced pain-like phenotype following CYP treatment, evidenced by attenuated CYP-induced changes at the physiological level. Global *Tmem97* deletion was also associated with altered bladder-wall structure upon injury, which may have contributed to these changes in physiological responses. Together, these findings suggest that CYP-induced visceral hypersensitivity in this IC/BPS model is *Tmem97*-dependent as predicted, but the opposite of what was hypothesized.

Our findings refine the current understanding of σ2/TMEM97 in pain modulation. Structurally distinct σ2/TMEM97 ligands reduce mechanical hypersensitivity and nocifensive behavior in neuropathic [6–8] and acute visceral pain models [9], supporting a role in nociception for σ2/TMEM97 engagement. Although pharmacological labeling of σ2/TMEM97 ligands as agonists and antagonists remains challenging [4], the results in the literature cited above are thought to be due to *Tmem97* activation leading to anti-nociception. In the present study, however, we found a context-dependent role of *Tmem97* in CYP-induced pain-like behavioral/physiological changes. In mechanical sensitivity testing, we found no obvious difference in 50% withdrawal threshold between WT and KO mice, with both groups responding to CYP treatment with decreases in 50% withdrawal threshold. This is consistent with layer-specific observed changes in our H&E staining showing effects of CYP on bladder tissue. In contrast to our hypothesis and the prevailing interpretation that *Tmem97* promotes anti-nociception, we found that loss of *Tmem97* was associated with reduced CYP-induced visceral motor responses. These data suggest that activation of *Tmem97* may be pro-nociceptive in the bladder pain model, indicating that σ2/TMEM97’s contribution to pain may be more context dependent.

Neuropathic and acutely evoked visceral pain models are mechanistically distinct from the chronic, inflammation-driven pathology produced by repeated CYP administration [8, 9, 26]. Consequently, σ2/TMEM97’s contribution to biological outcome may depend on tissue or injury context, given its proposed roles in several distinct pathways, such as calcium, lipid homeostasis, and the integrated stress response [27]. Moreover, pharmacological activation of σ2/TMEM97 and its constitutive genetic deletion are not equivalent manipulations. Ligand studies probe acute receptor engagement in an otherwise intact system, whereas our global KO deletes the receptor from development onward, which could allow for compensatory adaptation in downstream signaling pathways that are absent during acute pharmacological blockade.

Clinically, IC/BPS is defined by the co-occurrence of bladder pain and lower urinary tract symptoms, including urinary urgency and frequency [3]. In this study, however, CYP treatment produced pain-like phenotypes of increased abdominal mechanical hypersensitivity and urinary bladder distension-evoked visceromotor responses, without a corresponding change in voiding behavior in either genotype. This difference suggests that, at the time and dosage examined here, the CYP model recapitulates the sensory component of IC/BPS more robustly than its voiding component. Increased voiding frequency and dysfunction have been noted both within 24 hours of a single, acute high-dose CYP injection, and in repeated, chronic moderate dose regimens [28]. However, the repeated, moderate-dose CYP regimen used in our study produces a largely non-ulcerative pathology characterized by submucosal edema and urothelial hyperplasia rather than the severe mucosal injury associated with single high-dose CYP regime, consistent with previous descriptions of CYP-induced bladder inflammation [26]. In a previous study, we also failed to find voiding effects with the moderate dosing regimen [29]. In that study, we found no obvious major bladder histopathology changes from days 7-21 after the start of CYP model induction, which aligns with the absence of significant histological changes in WT mice in the present report.

Our *in situ* hybridization data showed *Tmem97* expression concentrated in the urothelium layer of WT mice. This distribution suggests distinct urothelial functions that could contribute to bladder function and sensation. The urothelium serves not only as a passive barrier between the blood but also as an active sensory-innervated tissue [30]. Umbrella cells release ATP in response to bladder stretch, which acts on P2X_2_/_3_ receptors on afferent nerve fibers to convey bladder filling, urgency, and pain information [31]. Enhanced urothelial ATP release has been shown in patients with IC/BPS [32], highlighting a potential association to localized urothelial *Tmem97* expression. If *Tmem97* modulates umbrella cell mechanotransduction or ATP release, its loss could directly blunt afferent signaling of bladder distension.

Another possible role of σ2/TMEM97 in the urothelial layer may relate to cell proliferation pathways such as the Wnt/β-catenin signaling [33]. CYP-induced bladder injury stimulates proliferation of CK14^+^ expressing basal urothelial cells, a process partly dependent on Wnt/β-catenin signaling pathway [34]. This regenerative response appears injury-specific. Basal cells have been shown to upregulate distinct proliferative cellular responses depending on the type of bladder insult, with urinary tract infection driving basal-cell expression of the microtubule-associated gene *Aspm* to regenerate superficial cells. On the other hand, IC/BPS-associated injury concentrates transcriptional responses within the basal layer itself along with denudation of superficial and intermediate cells [30]. *Tmem97* may contribute to this IC/BPS-relevant regenerative process rather than, or in addition to, sensory transduction. Future studies can investigate the role of σ2/TMEM97-specific pathways in urothelial-to-afferent signaling and in epithelial regeneration.

## 5. CONCLUSION

This study establishes the presence of σ2/TMEM97 in the bladder and provides the first characterization of its functional role in a preclinical model of IC/BPS. *In situ* hybridization confirmed complete loss of *Tmem97* mRNA expression in global *Tmem97* KO bladder tissue. In addition, it revealed that *Tmem97* mRNA is expressed across the urothelium, muscularis, and submucosa of WT bladder, with the highest expression localized to the urothelium. This distribution suggests a prominent role of the σ2/TMEM97 receptor being highly localized to urothelium and inner bladder lumen.

Physiologically, loss of *Tmem97* was associated with a reduced pain-like phenotype following CYP treatment. Global *Tmem97* KO mice exhibited an attenuated visceromotor response relative to WT mice. Histologically, CYP-treated *Tmem97* KO mice showed altered layer-specific bladder architecture, specifically a significant thickening of urothelium and muscularis compared to saline treatments. Together, these findings identify σ2/TMEM97 as a contributor to CYP-induced visceral hypersensitivity in the bladder as well as establish its relationship with the bladder urothelium, providing a foundation for future studies examining σ2/TMEM97’s cellular and mechanistic role in IC/BPS.

## 6. OTHER INFORMATION

### Author Contribution

BAJ, VMH, ZSH, MMH, BJK: Investigation. BAJ, VMH, NVP, MZK, BJK: Formal analysis. BAJ, VMH, MAO: Methodology. BAJ, VMH, ZSH, MMH, MAO, BJK: Conceptualization. BAJ, VMH, MZK, BJK: Writing – original draft. BAJ, VMH, and BJK: Resources. VMH, BJK: Supervision and project administration. BAJ, VMH, ZSH, MZK, MMH, MAO, NVP, and BJK: Writing -review & editing.

## Funding

This work was supported by the American Physiological Society Summer Undergraduate Research Fellowship (SURF) awarded to BAJ under the mentorship of BJK, the Texas Society for Microscopy Small Grants Program (BAJ/BJK), University of Texas at Dallas McDermott Graduate Fellowship (VMH), and National Institutes of Health grants F31NS129269 (VMH), T32NS073548 (VMH), R01DK115478 (BJK), and R61NS127271 (BJK).

## Acknowledgment

The authors thank Dr. LaKeisha Lewter and Dr. Jami L. Saloman for sharing protocols and providing constructive feedback on this work. The authors also thank Dr. Theodore J. Price and members of the Center for Advanced Pain Studies for valuable scientific discussions and feedback through the project. The authors thank Dr. Daniel J. Liebl (DJL) for donating transgenic mice. Finally, the authors thank Lauren Olubori, Rebekah Simcik, and the entire Kolber Pain & Stress Lab for their support in making this project possible. We further acknowledge the Hobson Wildenthal Honors College and Anson L. Clark Program at UT Dallas for supporting BAJ’s research experience and enabling him with resources and opportunities as an undergraduate researcher.

## Notes

### Competing Interest Statement

The authors have declared no competing interest.

